# Transcriptome profiling of ZZ and ZW testes following high-temperature-induced masculinization in a genotypically sex-determined zebrafish (*Danio rerio*) strain

**DOI:** 10.64898/2026.12.23.775764

**Authors:** Alejandro Valdivieso, Catherine Wilson, Francesc Piferrer, John H. Postlethwait

## Abstract

Sex determination in fish is a complex process influenced by various genetic and environmental factors that sometimes leads to a mismatch between genotypic and phenotypic sex. In zebrafish (*Danio rerio*), a model organism for studying vertebrate development, natural populations exhibit a ♀ZW/♂ZZ sex-determination system with a sex-associated region on chromosome 4 (*sar4*). In ZZ individuals, gonads always develop into testes, but in ZW (or WW) zebrafish, elevated temperature during a critical period of gonadal development can cause individuals that would otherwise form ovaries to develop testes instead, making them neomale. Differences in gonadal gene expression between ZZ males (ZZm) and ZW neomales (ZWm) in zebrafish remain unknown. By exposing larvae to elevated temperatures during gonadal development (18 to 34 days post-fertilization, dpf), we assessed the molecular mechanisms underlying high-temperature-induced masculinization. Transcriptomics revealed that under control conditions (28°C), ZZm and ZWm testes at 90 dpf exhibited nearly identical gene expression patterns, indicating that the W chromosome normally has minimal influence on the testicular transcriptome. Elevated temperatures (34°C or 36°C), however, induced family-specific transcriptional responses, with ZWm testes at 90 dpf showing partial retention of an oogenic transcriptomic signature. Variance partitioning analysis highlighted genotype as the dominant factor influencing gene expression variation, with ZZm testes enriched in male-specific metabolic pathways (e.g., PPAR signaling). Conversely, ZWm testes retained distinct oogenic signatures, including expression of eggshell genes and the oocyte gene *bmp15*. These findings underscore the interplay among genetic background, sex genotype, and environmental cues in shaping sex differentiation and reveal the residual feminizing influence of the W chromosome even in phenotypically male zebrafish, thereby advancing our understanding of sex-determination plasticity in vertebrates and its implications for reproductive biology.

## Introduction

Sex chromosomes have been evolutionarily stable in homeothermic vertebrates for 100 million years or more, with XX females and XY males in mammals and ZW females and ZZ males in birds, and major sex-determining genes have remained virtually unchanged in the heterogametic sex, SRY in mammals and DMRT1 in birds (Bull, 1983; Berta et al., 1990; Sinclair et al., 1990; Koopman et al., 1991; Smith et al., 2009; Ohno, 2013; Xu and Zhou, 2020; Estermann et al., 2021). In contrast, other vertebrate lineages experienced rapid evolutionary shifts both in chromosomal mechanisms and in the roles of environmental factors. Many non-avian reptiles depend on temperature during the sensitive developmental stage (Crews et al., 1994; Alam et al., 2018; Moeller, 2013), as do several fish species (Conover and Heins, 1987; Yao and Capel, 2005; Ospina-Alvarez and Piferrer, 2008). Temperature can even affect the sex of certain fish with sex chromosomes, including medaka (*Oryzias latipes*, ♀XX/♂XY) and the Chinese tongue sole (*Cynoglossus semilaevis*, ♀ZW/♂ZZ) (Hattori et al., 2007; Shao et al., 2014). The mechanism of sex determination in zebrafish (*Danio rerio*) remains incompletely understood, despite its extensive use as a model organism, exhibiting influences from genetic and environmental factors (Webster et al., 2017; Santos et al., 2017; Kossack and Draper, 2019; Ye and Chen, 2020; King et al., 2020; Valdivieso et al., 2020; Aharon and Marlow, 2022; Hsu and Chung, 2024).

When the most common laboratory strains of zebrafish (AB and Tuebingen, TU (Suurväli et al., 2020) are subjected to abnormal and somewhat detrimental environmental conditions during early development, they often display distorted male-biased sex ratios because some fish that would otherwise develop as females instead become males (Lawrence et al., 2008; Santos et al., 2017). Factors identified as causing sex reversal in zebrafish include increased fish density (Liew et al., 2012; Pereira et al., 2025; Ribas et al., 2017b, 2017c; Valdivieso et al., 2023), hypoxia (Shang et al., 2006), exposure to gamma rays (Walker-Durchanek, 1980), the absence of light cycles (Villamizar et al., 2012), and inbreeding (Lawrence et al., 2008). Nonetheless, the most extensively studied factor in zebrafish is temperature (Uchida et al., 2002; Abozaid et al., 2012; Liew et al., 2012; Ribas et al., 2017a). These sex-reversed individuals are also known as neomales (Baroiller and D’Cotta, 2016). Several studies revealed that skewed sex ratios in response to heat and high density are family-specific, resulting in varying percentages of masculinization (Valdivieso et al., 2020, 2022, 2023; Ribas et al., 2017a, 2017b, 2017c; Hosseini et al., 2019b, 2019a, 2022).

Although laboratory strains appear to exhibit polygenic sex determination (Bradley et al., 2011; Anderson et al., 2012; Liew et al., 2012; Howe et al., 2013), more “natural strains” (e.g., Nadia, EkkWill, WIK, and Cooch Behar) possess a sex-associated region on chromosome-4 (*sar4*) that contains a sex determination locus with transmission genetics compatible with a ZZ/ZW system (Wilson et al., 2014). Despite the presence of a major sex-determination gene in *sar4*, sex determination in these strains can still be influenced by environmental factors (Anderson et al., 2012; Wilson et al., 2014; Valdivieso et al., 2022). In these strains, ZZ zebrafish consistently develop into males, and while ZW fish usually become females, some do develop as males (Wilson et al., 2014; Valdivieso et al., 2022; Wilson et al., 2024). Because some ZW fish become fertile males, the Z sex chromosome tends to become lost in small laboratory populations, presumably by drift. Additionally, exposure to elevated temperatures during gonadal development significantly increases the percentage of neomales in both ZW and WW zebrafish, similar to domesticated strains (Valdivieso et al., 2022). PCR primers targeting sex-linked polymorphisms enable the identification of the Z and W chromosomes (Wilson et al., 2014; Valdivieso et al., 2022). Zebrafish strains most widely used in laboratories globally, AB and TU, were developed for ease of mutation screening using either repeated rounds of gynogenesis or inbreeding to eliminate naturally occurring recessive lethal alleles (Streisinger et al., 1981; Walker-Durchanek, 1980; Mullins et al., 1994) and are likely homozygous for the W chromosome (WW), with autosomal alleles becoming artificially selected tending to result in approximately a 50% female-to-male ratio (Wilson et al., 2014).

Zebrafish gonadogenesis begins when the primary germ cells (PGCs) coalesce in the lateral mesoderm (Yoon et al., 1997). In domesticated zebrafish strains, gonads initially develop into a “juvenile ovary” containing meiotic oocytes in all individuals. Later, in about half of the individuals, these meiotic oocytes regress through an apoptosis-driven process, leading to testis development (Takahashi, 1977; Rodríguez-Marí et al., 2010; Luzio et al., 2015, 2016; Kossack and Draper, 2019; Maack and Segner, 2003; Uchida et al., 2002, 2004; Wang et al., 2007). In contrast, in zebrafish lines not well-adapted to laboratory conditions, such as the Nadia (NA) strain, gonads in all ZZ individuals develop directly into testes without passing through the juvenile oocyte stage (Hsu and Chung, 2024; Wilson et al., 2024), implying either that a dominant oocyte-determining factor resides on the W chromosome or that two copies of the Z are necessary for testis development.

An outstanding question is: Does the sex determining system in zebrafish continue to operate throughout life or only during a sensitive period in larval development? Under the ‘sensitive period hypothesis’, a dominant feminizing sex-determining factor on the W chromosome (or a dosage-sensitive factor on the Z chromosome) could operate solely at the time of sex determination, and after this period, gene expression in ZZm and neomales (ZWm) would remain identical. Under the alternative, ‘continuous hypothesis’, the W chromosome (or Z-chromosome dosage) might continue to influence and partially feminize gene expression patterns in ZWm neomales even after sexual differentiation into adulthood. Supporting evidence for the continuous hypothesis is that mutants lacking bone morphogenetic protein 15 (*bmp15*) or nanos C2HC-type zinc finger protein 3 (*nanos3*) activity can develop and reproduce as females, later changing their phenotypic sex to become males when their oocyte reserves diminish (Dranow et al., 2016, 2013), indicating that ongoing gene action is necessary to maintain the ovarian phenotype. These two hypotheses make different predictions regarding gonad gene expression patterns in different sex phenotypes/genotypes. We aimed to test these predictions to see whether the W chromosome (or Z dosage) induces distinct gene expression patterns in ZWm neomales compared to ZZm males during testis development, despite their phenotypic similarities.

## Materials and methods

### Experimental design and zebrafish families

The zebrafish Nadia strain (NA, ZDB-GENO-030115-2) samples derived from a previous experiment on the effects of temperature on sex ratios (Valdivieso et al., 2022) in which Nadia larvae were subjected to elevated temperatures, leading to a significant genotype-by-environment interaction during sex determination and differentiation in six Families #1–6 of the Nadia strain. Two thermal experiments were conducted: in “Experiment I” the larvae from Families #1–3 were each split and exposed to temperatures of 28°C or 36°C, while in “Experiment II” the larvae from Families #4–6 were exposed to temperatures of 28°C or 34°C (**Table S1**). Both thermal experiments showed high temperature stress relative to the 28°C control and were performed at different times at the same zebrafish facility (University of Oregon Zebrafish Facility). Briefly, all offspring (Families #1–6) were produced from six independent mating pairs with genotypes: ♀ZW × ♂ZZ. For each family, 20 larvae were distributed into each of six tanks and raised until 18 days post-fertilization (dpf) at 28°C. At 18 dpf, three tanks from Families #1–6 were subjected to 28°C (control group), while the remaining three tanks from Families #1–3 and three tanks from Families #4–6 were exposed to 36°C and 34°C, respectively. Larvae of tanks subjected to elevated temperatures were placed within a dedicated environmental chamber programmed to gradually increase the water temperature (reaching 34°C or 36°C) by 22 dpf. The temperature was maintained constant until 30 dpf, after which it was gradually decreased, reaching 28°C again at 34 dpf. At 34 dpf, the tanks exposed to elevated temperatures were positioned alongside control tanks in the same recirculating water system facility. Zebrafish were fed *ad libitum* (Mason et al., 2016). At 90 dpf, their phenotypic sex (testes or ovaries) was determined using a dissecting microscope, and their genotypic sex (i.e., ZZ or ZW) was determined through PCR analysis (Valdivieso et al., 2022). Gonads were immersed in RNAlater™ solution (Invitrogen, USA) and stored at –80°C.

### RNA-seq analyses and variance partition analysis

Total RNA was extracted using Trizol reagent (Invitrogen, USA). RNA quality, concentration, and purity were assessed with an Agilent RNA 6000 Nano Kit (Agilent, USA), a Qubit™ RNA BR (Broad-Range) Assay and Qubit 3 Fluorometer (ThermoFisher, USA), and Dynabeads™ mRNA purification kit (Invitrogen, AM1924), following the manufacturer’s instructions. Strand-specific (cDNA) sequencing libraries were prepared using the NEXTflex™ Rapid Directional qRNA-Seq™ Kit (Bio Scientific Corporation). Samples were sequenced on Illumina HiSeq 4000 with a paired-end 2×150 bp at the Genomics & Cell Characterization Core Facility service (GC3F) at the University of Oregon. Quality-checked reads were processed using FastQC software (v.0.11.2) (Andrews, 2010), followed by the PCR-duplicate removal pipeline Dupligänger (Sydes, 2019). Adapter sequences were removed using Cutadapt software (v.2.0) (Martin, 2011), and sequences requiring an average Phred score of 20 across five nucleotides, with a minimum read length of 30 nucleotides for read retention, were trimmed with Trimmomatic software (v.0.38) (Bolger et al., 2014). Trimmed reads were mapped to the zebrafish genome (GCA_000002035.4) using HISAT2 (v.2.2.1) (Kim et al., 2015). Abundances of transcripts per gene were quantified using the “strict” mode by the Htseq software (v.0.11.1) (Anders et al., 2015). For gene expression analysis, we used the “*DESeq2”* package (v.1.42.1) (Love et al., 2014). First, low-expressed genes (≤ 15 transcripts) were filtered out; then, normalization and log transformation using the *rlog()* function were applied. Differentially expressed genes (DEGs) were identified with a log_2_ Fold Change (log_2_ FC) threshold of 0 with a False Discovery Rate (FDR) < 0.05. To quantify the contribution of multiple biological factors to the overall variance in gene expression, we applied a variance partitioning approach using the “*variancePartition”* (v.1.36.3) package (Hoffman and Schadt, 2016). A linear mixed model was fitted to each gene using the *fitExtractVarPartModel()* function. To identify genes with unusually high variance explained by each factor, we calculated the mean and standard deviation (SD) of the variance fraction explained by each factor across all genes. Genes were classified as outliers if their variance exceeded the mean variance fraction + 1.75 × SD. For each outlier gene, the corresponding gene identifier and variance fraction were retained for downstream analyses.

### Gene Ontology (GO-terms) and Kyoto Encyclopedia of Genes and Genomes pathways (KEGG) pathways analysis

The Gene Ontology terms (GO-terms) and the Kyoto Encyclopedia of Genes and Genomes pathways (KEGG) analyses were conducted using the Database for Annotation, Visualisation, and Integrated Discovery (DAVID, v.2024q4) platform (Huang et al., 2009; Sherman et al., 2022). Only the Biological Process (BP) GO-terms with FDR < 0.05 were retained.

### Statistical analysis

Computational analysis was performed using R software (v.4.3.2) (Team, 2021), and plots were created using the “*ggplot2”* (v.3.3.0) (Wickham, 2016) with “*ggrepel”* (v.0.9.5) (Slowikowski, 2020) and *“ggforce”* (v.0.4.2) packages (Pedersen, 2019). The *“data.table”* (v.1.15.4) (Dowle and Srinivasan, 2019) and *“dplyr”* (v.1.1.4) (Wickham et al., 2020) packages were used for data manipulation. Outlier samples were checked using the *PcaGrid* function from the “*rrcov”* package (v.1.5-5) (Todorov and Filzmoser, 2009). Volcano plots were created using the “*ggvolc*” package (v.0.1.0).

## Results

### Morphologies and sex reversal

As determined from an initial analysis of all six families of Nadia strain zebrafish reported by (Valdivieso et al., 2022), larvae exposed to elevated temperatures during sex differentiation (18–34 dpf) had significantly higher proportions of phenotypic males than controls (**Figure S1A**). This increase was due to masculinization of ZW individuals that would otherwise have developed as females (**Figure S1B**). To investigate the impact of heat treatment on gonadal development between ZZm and ZWm, the gonadosomatic index (GSI) was evaluated under control and elevated temperature conditions. Results showed no significant morphological differences between ZZm and ZWm genotypes among treatments (**Figure S1C**). These findings align with the GSI results of males from the AB strain exposed to elevated temperatures, as reported by (Wang et al., 2022). For our experiment, two of the six families were selected to capture genetic variation: Family #3 from Experiment I and Family #5 from Experiment II, hereafter referred to as Family-A and Family-B, respectively. These two experiments were conducted independently and at different temperatures (36°C for Family-A and 34°C for Family-B) to explore their effects. Both families exhibited similar percentages of phenotypic males at 28°C (68.51% and 71.43%, respectively), whereas a 50% male ratio would be expected under a 1:1 ZZ/ZW genotypic sex ratio. This excess of ∼20% males at the population level indicates that approximately 40% of ZW individuals underwent sex reversal and developed as neomales. In contrast, their siblings exposed to elevated temperatures showed a significant increase in the percent of males from baseline (Family-A: χ² = 13.88, N = 102, *P* < 0.001; Family-B: χ² = 16.76, N = 116, *P* < 0.001), reaching 100% in Family-A at 36°C and 98.3% in Family-B at 34 °C (**Figure S1D**). These results indicate that high temperatures caused nearly all of the ZW individuals to become neomales. For transcriptomic analyses, in each family, whenever possible, four males (ZZm), four neomales (ZWm), and four females (ZWf) were selected from each temperature treatment, resulting in 41 gonadal samples out of a maximum of 48 possible (**Table S2**). The shortfall is due to the high-temperature treatment (36°C), in which nearly all ZW individuals underwent sex reversal and developed as males, leaving only one female available for sampling.

### Transcriptomic profiling of adult gonads

From the 41 cDNA libraries, an average of 4,732,221 ± 2,257,841 reads with an alignment to the genome of 76.5 ± 4.9% per sample were obtained (**Table S3**). Some of the misalignment was likely due to sequence differences between the wild Nadia strain and the genome assembly, which was derived from significantly diverged laboratory strains. No samples were identified as outliers (**Figure S2**). Principal component analysis (PCA) of gonadal transcriptomes across all samples revealed that phenotypic sex was the main source of transcriptomic variation (i.e., ovaries *vs*. testes, PC1), irrespective of genotype or thermal treatment (**Figure S3**). Under control conditions (28°C), the second principal component further distinguished samples according to family background (**Figures 1A** and **S3**). Notably, in phenotypic males, clustering was driven more strongly by family identity than sex-chromosome genotype (ZZm or ZWm). At elevated temperatures (34°C and 36°C), gonads from both ZZm males and ZWm neomales from Family-A exposed to 36°C exhibited highly similar transcriptomic profiles (**Figure 1B**), closely resembling those observed at 28°C (**Figure S3**). In contrast, phenotypic males from Family-B exposed to 34°C exhibited more dispersed transcriptomic profiles, with reduced similarity to their counterparts at 28°C and a notable shift toward clustering with the Family-A phenotypic males (**Figures 1B** and **S3**).

**Figure 1.**
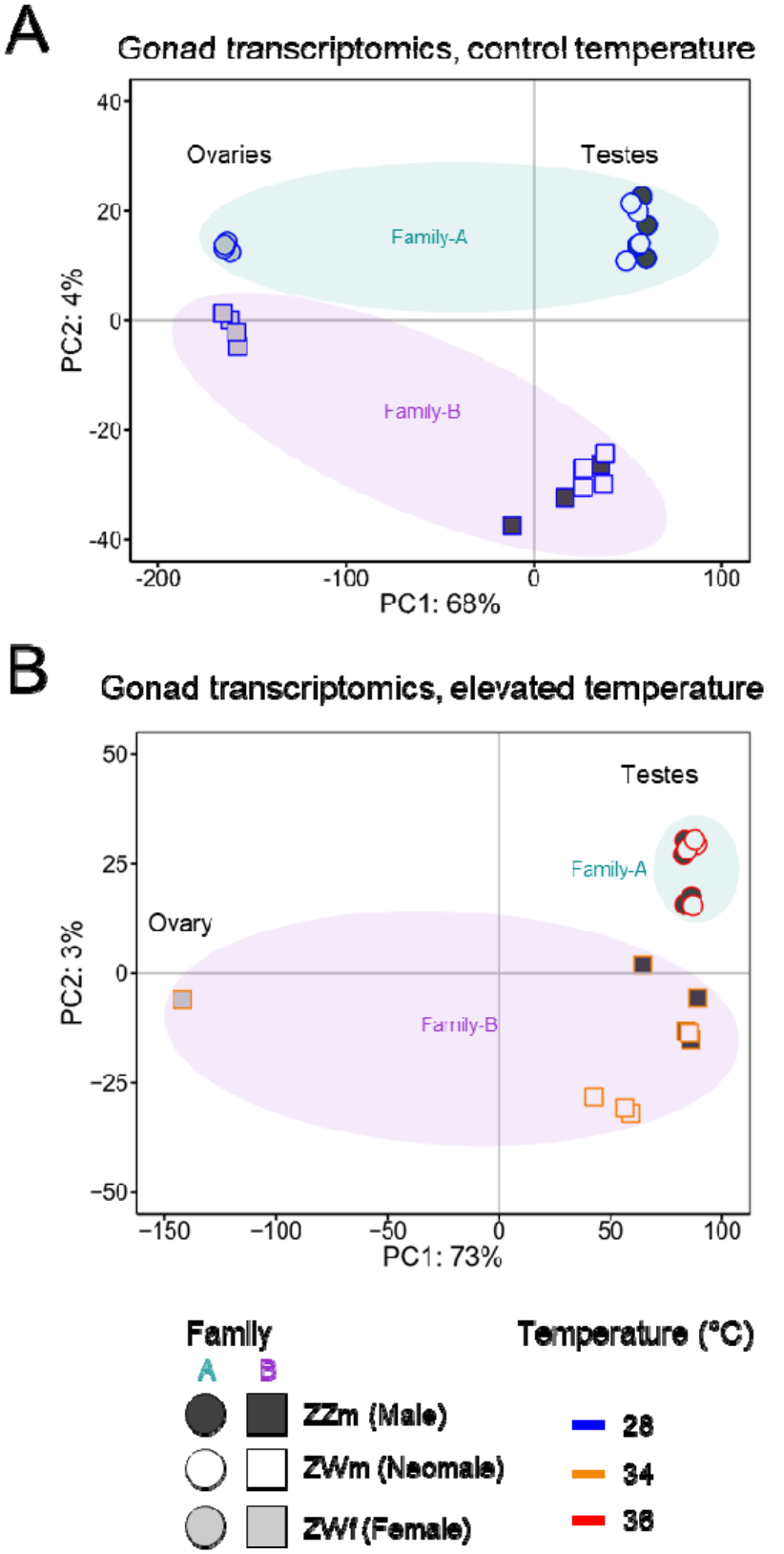
Principal Component Analysis (PCA) of Gonads of ZWf, ZZm, and ZWm fish. **A)** Gonads of ZWf (female, filled in grey), ZZm (genetic male filled in black), and ZWm (neomales filled in white) fish exposed to control temperature (28°C, blue outline). **B)** Gonads of the same genotypes exposed to elevated temperature (Family-B, 34°C, orange outline; and Family-A, 36°C, red outline). Ovaries and testes are shown for Family-A (circle) and Family-B (square).

Gonadal transcriptomes clustered primarily by phenotypic sex rather than sex chromosome genotype, with family background exerting a substantial influence. Exposure to elevated temperatures revealed clear family-specific divergences. These findings highlight the importance of accounting for familial effects in transcriptomic analyses and suggest that thermal stress can amplify such differences in phenotypic males independently of their sex chromosome genotype.

### Differentially expressed genes in ZZm and ZWm testes in Nadia zebrafish under normal conditions, and the effects of elevated temperature

At 28 °C (control conditions), comparisons of ZZm *vs*. ZWf and ZWm *vs*. ZWf yielded 15,883 and 15,830 DEGs in Family-A, and 14,921 and 15,327 DEGs in Family-B. While comparing phenotypic male and female gonadal transcriptomes was not the primary objective of this study, these results provided a reference point by aligning with previous findings in domesticated zebrafish strains (Hosseini et al., 2019b; Ribas et al., 2017a), thereby reinforcing the validity of our subsequent analyses. Direct comparison of gene expression between the ZZm and ZWm testes, where sex chromosome genotype is the only variable, provides critical insights into the molecular mechanisms underlying the testicular transcriptome in zebrafish. To ensure the robustness of our findings, analyses were conducted independently within each family, thereby controlling for potential confounding effects of genetic background that became apparent in the PCA results (**Figure 1**).

We focused exclusively on males to address two central questions: 1) How do different sex-chromosome genotypes (ZWm *vs*. ZZm) respond to the same thermal environment, and 2) How are the transcriptomic profiles of the same genotype modulated by varying temperature?

#### 1) Testes with different sex-chromosome genotypes (ZZm vs. ZWm) exposed to the same temperature conditions show a genotype-specific transcriptional response

We compared the transcriptomes of ZWm and ZZm testes from fish exposed to 28°C and identified two over-expressed genes in Family-A (*fgd6* and *zgc:158445* genes) but none in Family-B (**Figures S4A**, **S5**, and **Table S4**). These results indicated that under normal conditions, gonadal development proceeds with minimal transcriptomic differences between ZZm and ZWm males in both families, suggesting that the W chromosome is largely silenced in the adult testis environment under non-stressed conditions.

In contrast, under elevated temperature, the comparison of ZWm and ZZm testes revealed seven DEGs in Family-A at 36°C (*muc5.2*, *aff2*, *krt5*, *ptgdsb.1*, *p2rx3a*, *tmem144b*, and *msnb* genes), and 410 DEGs in Family-B at 34°C (**Figures S4B**, **S5**, and **Table S4**). Of note, only the transmembrane protein 144b (*tmem144b)* gene, a carbohydrate transmembrane transporter, was shared between the DEG sets of Family-A and Family-B. Functional enrichment analysis of the 410 DEGs identified in ZWm *vs*. ZZm testes in Family-B at 34°C revealed twelve significantly enriched GO-terms, such as Fertilization (GO:0009566), Sexual reproduction (GO:0019953), and Developmental process involved in reproduction (GO:0003006), highlighting key biological processes potentially affected in the temperature-driven transcriptional response (**Table S5**). Among genes participating in three GO-terms, we observed that the ZWm testes at 34°C in Family-B showed over-expression of genes in Ovarian process (*zp2*, *zp3*, *zp3a*, *zp3b*, *zp3c*, *zp3e*, *zp3f*, *zpcx*, *bmp15*, *figla*, *zglp1*, *zar1*, *zar1l*, *buc*, *igf2bp3*, *slbp2*), Germ cell maintenance (*nanos3*, *rbpms2b*) and cell cycle and maturation (*birc5b* and *trim36*), along with *dazl* (which functions as a master regulator of gene expression during gametogenesis) and *pld6* (which acts as a guardian of the germline genome, controlling transposons and supporting gamete maturation) (**Table S5**).

#### 2) Testes with the same sex-chromosome genotype exposed to different temperatures revealed the impact of thermal environment on genotype-specific transcriptional plasticity

To assess the effect of elevated temperature on chromosomally ZWm testes, we compared individuals reared at elevated temperatures (36°C in Family-A and 34°C in Family-B) *vs*. their respective controls at 28°C. In Family-A, thermal exposure resulted in 49 DEGs in ZWm testes, indicating a clear temperature-sensitive transcriptional response. Among these DEGs, genes involved in transcriptional regulation and cell cycle control showed consistent changes, with *klf11b* being over-expressed at high temperature, whereas the *cdkn1a* and *msnb* genes were under-expressed. In addition, several stress- and cellular homeostasis-related genes, including *zranb1b*, *wdr60*, *ywhae1*, *sesn1*, *ruvbl1*, and *rnf4,* were activated, suggesting activation of molecular pathways associated with thermal stress adaptation (**Figures S4B**, **S5**, and **Table S6**). Within-family comparisons of ZZm testes reared at 36°C *vs*. 28°C revealed 20 and 1,528 DEGs in Family-A and Family-B, respectively (**Figures S4B**, **S5**, and **Table S6**).

In Family-A, the 20 temperature-sensitive DEGs included the vitellogenin 1 gene (*vtg1*, female-associated gene), which was strongly under-expressed (log₂ FC = –5.98) at high temperature. This pronounced repression of *vtg1* indicates that elevated temperature reinforces the male transcriptional program in ZZm. In addition, several genes involved in cellular stress adaptation, metabolic regulation, and tissue remodeling (*socs3b*, *bckdhbl*, *atp1a1a*.*4*, *tufm*, *ddx43*, *pcolce2b*, *rnd3b*) were over-expressed at high temperature, consistent also with the activation of homeostatic and adaptive cellular responses to thermal stress. In ZZm testes of Family-B (36°C *vs*. 28°C), from the 1,528 DEGs we identified 15 significant GO-terms including Fertilization (GO:0009566), Sexual reproduction (GO:0019953), Cellular process involved in reproduction in multicellular organism (GO:0022412), Developmental process involved in reproduction (GO:0003006), Multicellular organismal reproductive process (GO:0048609) along with Metabolic process (GO:0008152) and Myeloid cell homeostasis (GO:0002262) (**Figures S4B**, **S5**, and **Table S7**). Among the genes involved in the GO-terms of Sexual reproduction (GO:0019953), the ten over-expressed genes included those involved in germ cell development like *piwil1, adad1, syce2*, and *ddx4*, and 51 under-expressed genes, including the oocyte genes *gdf9, figla*, and *pgrmc2* (**Table S7**). Additionally, the KEGG analysis of the 1,528 DEGs from ZZm testes of Family-B (36°C *vs*. 28°C) were participating in the Oocyte meiosis (dre04114) pathway with 22 involved genes, of which six were over-expressed (e.g., *adcy2b, calm1a*, and *calm3b*), and 16 genes were under-expressed (e.g., *mos*, *ccnb2*, and *cth1*) (**Table S8**). Additionally, the Oxidative Phosphorylation (dre00190) pathway, a critical process for meeting cellular energy demands, especially under stress conditions, showed 24 out of 25 DEGs over-expressed (**Table S8**). Together, these results indicate that elevated temperature induces a profound dysregulation of conserved meiotic and reproductive pathways in ZZm testes, characterized by repression of oocyte-specific genes and altered regulation of shared meiotic signaling components.

Taking results globally (**Figure S5**), under control conditions (28°C), the ZWm and ZZm testes exhibited minimal transcriptomic differences, with only two DEGs in Family-A and none in Family-B, indicating that sex-chromosome genotype alone has little impact on testicular gene expression in normal culture conditions. In contrast, elevated temperature revealed pronounced genotype- and family-specific transcriptional responses. In Family-A, ZWm testes at 36°C showed seven DEGs, whereas Family-B ZWm testes at 34°C displayed 410 DEGs, including over-expression of ovarian-associated genes (e.g., *zp* genes, *bmp15*, and *figla*) and under-expression of germline maintenance genes (*dazl* and *pld6*), suggesting a partial activation of ovarian programs under heat stress in ZWm fish. Comparisons within the same genotype across temperatures further highlighted this plasticity: ZWm testes exhibited 49 DEGs in Family-A and none in Family-B, while ZZm testes showed 20 DEGs in Family-A and 1,528 DEGs in Family-B. The latter included genes involved in reproductive processes (e.g., *piwil1*, *adad1*, and *ddx4*), oocyte meiosis, oxidative phosphorylation, metabolism, and myeloid cell homeostasis, indicating extensive transcriptional remodeling under heat stress. Overall, these results demonstrate that elevated temperature unmasks latent sex-chromosome–dependent plasticity in zebrafish testes. While ZZm testes respond to heat stress primarily through metabolic and spermatogenic remodeling, ZWm testes exhibit a genotype-specific susceptibility to partial feminization at the transcriptional level, an effect largely absent under control conditions.

### Variance partitioning analysis reveals different gene expression patterns in the testes of ZZm and ZWm adult zebrafish exposed to elevated temperature

To better understand the factors contributing most to gene expression variance between the ZZm and ZWm testes of zebrafish and the effects of temperature in each genotype, we used a linear mixed model to disentangle the relative contributions of genotype and the effects of elevated temperature. Using the variance partitioning framework described above, we subsequently restricted our analyses to genes with unusually high expression variability.

#### 1) Differences between the ZWm vs. ZZm testes at 28°C

We wondered how similar the transcriptomes of ZWm and ZZm testes were when exposed to 28°C. Variance partitioning was performed using the model: Gene expression in testes (12,946 genes) ∼ Genotype + (1|Family), where sex chromosome genotype was coded as ZWm = 1 and ZZm = 0 (reference group). This model estimates the proportion of variation in gene expression explained by genotype while accounting for Family as a random factor. On average, 5.3% of the variation in ZWm was explained by genotype, whereas 16.2% was attributable to the Family factor (**Figures 2A**–**B**). Notably, a large proportion of the variation in gene expression remained unexplained by either genotype or Family (residuals). This residual variation likely reflects a combination of biological noise, individual differences in gonadal development, micro-environmental effects, and technical variation inherent to RNA-seq measurements. Such residuals are expected in complex organs and highlight the heterogeneity of gene expression among individuals. These results suggest that ZWm testes at control conditions do not exhibit substantial transcriptomic differences compared to ZZm testes, emphasizing the importance of genetic background in environmental sex determination studies. The analysis identified 864 genes for which between 18.2% and 66.0% of their expression variation showed strong temperature sensitivity (**Table S9**). The KEGG enrichment analysis highlighted Steroid biosynthesis (dre00100), RIG-I-like receptor signaling (dre04622), Spliceosome (dre01100), Necroptosis (dre04217), and Herpes simplex virus 1 infection–related (dre03040) pathways (**Figure 2C**). Collectively, these enriched pathways indicate that transcriptional differences between ZWm and ZZm testes under control conditions are primarily associated with antiviral and innate immune responses, as well as steroidogenic functions.

**Figure 2.**
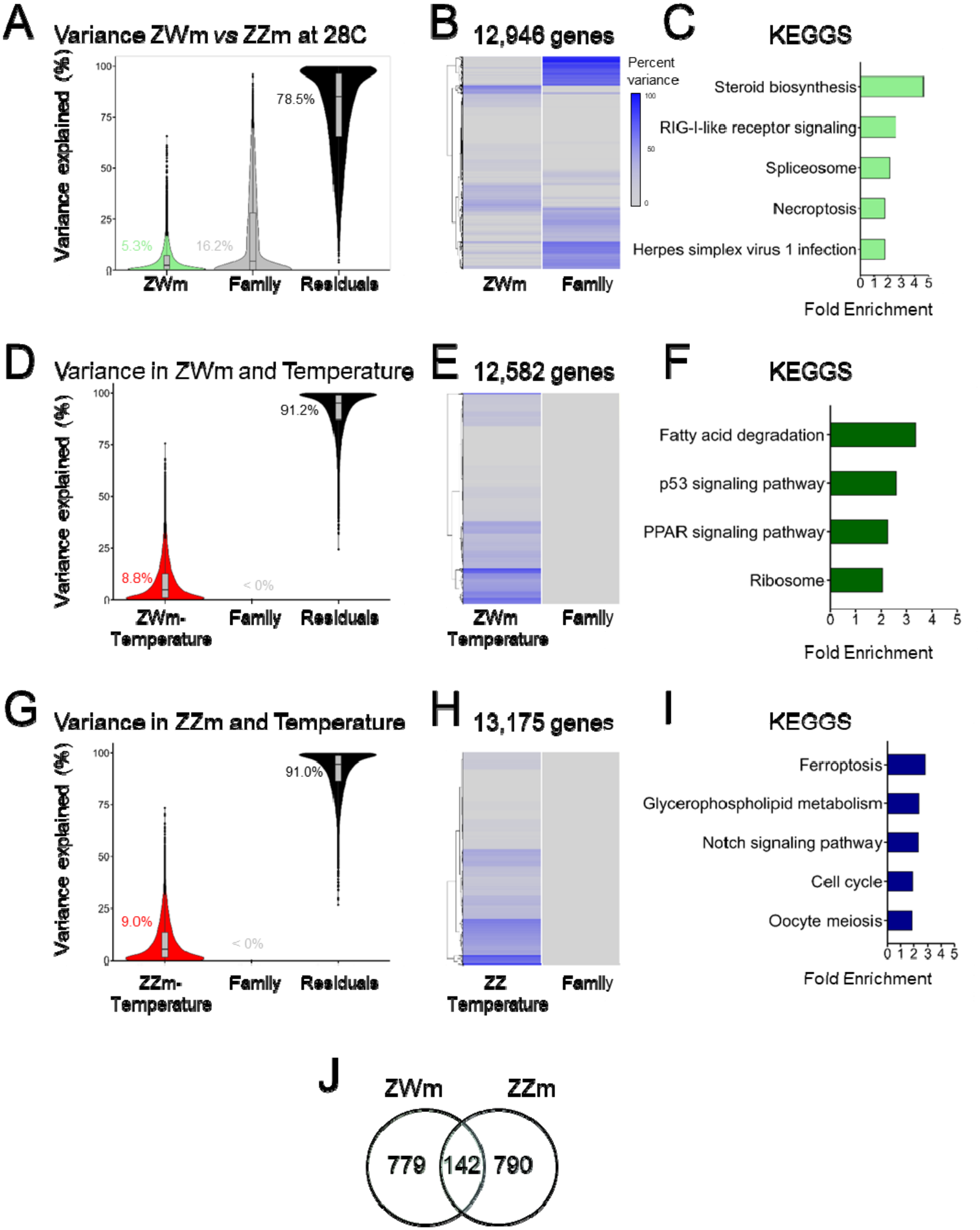
Variance partitioning of testis transcriptomes, heatmaps of high-variance genes, and KEGG pathway enrichment. **A)** Variance partitioning of ZWm *vs.* ZZm at 28°C (control) with Family as covariate. **B)** Heatmap of 12,946 genes and **C)** KEGG pathway enrichment of the 864 genes with the highest variance (mean + 1.75 standard deviations). **D)** Variance partitioning of ZWm testes and the effect of temperature (28°C, 34°,C and 36°C) with Family as covariate. **E**) Heatmap of 12,582 genes and **F)** KEGG pathway enrichment of the 921 highest variance (mean + 1.75 standard deviations). **F)** Variance partitioning of ZZm testes and the effect of temperature (28°C, 34°C, and 36°C) with Family as covariate. **G**) Heatmap of 13,175 genes and **H)** KEGG pathway enrichment of the 921 highest variance (mean + 1.75 standard deviations). **J)** Venn diagram between temperature-responsive genes in ZWm (921 genes) and ZZm (932 genes) shared between genotypes.

Although ZWm and ZZm testes did not differ markedly at the global transcriptomic level at 28°C, variance partitioning revealed a small but detectable contribution of sex-chromosome genotype to gene expression variation. Importantly, this genotype-associated signal was not characterized by the activation of ovarian or oocyte-specific gene programs, indicating that ZWm testes do not exhibit overt feminization under control conditions. Instead, genotype-associated genes were enriched for pathways related to immune surveillance, regulated cell death, RNA processing, and steroid biosynthesis, processes commonly involved in tissue homeostasis and hormonal regulation. These signatures do not in themselves indicate predisposition for sex reversal or feminization signatures. Rather, they may reflect subtle physiological differences in gonadal regulation linked to the presence of the W chromosome. Notably, immune- and cell-death–related pathways have been proposed as early or indirect indicators of tissue sensitivity to environmental stress in vertebrate gonads. In this context, the modest genotype-associated immune signatures observed in ZWm testes at 28°C are unlikely to reflect feminization per se, but may contribute to an increased susceptibility of ZWm gonads to transcriptional reprogramming under elevated temperature, as observed in subsequent analyses.

#### 2) Effects of temperature in ZWm testes transcriptome

To learn more about the effects of elevated temperatures, we focused on the ZWm testes transcriptome exposed at 28°C, 34°C, and 36°C and performed variance partitioning: Gene expression in testes (12,582 genes) ∼ Temperature (28°C as reference temperature) + (1|Family). This model estimates the proportion of total gene expression variance in ZWm that can be attributed to temperature while accounting for Family as a random factor. On average, 8.8% of the variation in gene expression was attributable to temperature effects in ZWm testes (**Figures 2 D–F**). Analysis identified 921 genes for which between 27.2% and 75.6% of their expression variation showed strong temperature sensitivity (**Table S10**). KEGG enrichment analysis highlighted Fatty acid degradation (dre00071, Peroxisome Proliferator-Activated Receptor (PPAR) signaling, dre03320); p53 signaling (dre04115), and Ribosome biogenesis (dre03010). KEGG enrichment analysis of temperature-sensitive genes in ZWm testes revealed pathways related to fatty acid degradation and PPAR signaling, together with activation of the p53 signaling pathway and ribosome biogenesis. PPAR signaling is a central regulator of lipid metabolism and energy homeostasis, and its modulation under elevated temperature likely reflects metabolic reprogramming required to cope with increased energetic demands. In parallel, activation of the p53 pathway is consistent with a canonical cellular stress response, potentially reflecting heat-induced challenges to cell cycle regulation and genome integrity. Notably, the p53 signaling has been implicated in gonadal stress responses and sex differentiation plasticity in teleost fishes, where it can act as an upstream regulator of cell fate decisions under adverse environmental conditions. In this context, the activation of the p53 signaling in ZWm testes under elevated temperature does not by itself indicate feminization or sex reversal, but may contribute to an increased susceptibility of ZWm gonads to transcriptional reprogramming under thermal stress. This interpretation is consistent with the observation that ovarian-associated gene expression emerges in ZWm testes only under elevated temperature, and not under control conditions.

#### 3) Effects of temperature in ZZm testes transcriptome

To focus on the ZZm testes transcriptome exposed at 28°C, 34°C, and 36°C, we performed variance partitioning: Gene expression in testes (13,175 genes) ∼ Temperature (28°C as reference temperature) + (1|Family). This model estimates the proportion of total gene expression variance in ZZm that can be attributed to temperature while accounting for Family as a random factor. On average, 9.0% of the variation in gene expression was attributable to temperature effects in ZZm testes (**Figures 2 G–H**). The analysis identified 932 genes for which between 27.0% and 73.4% of their expression variation showed strong temperature sensitivity (**Table S11**). KEGG enrichment highlighted Ferroptosis (dre04216), Glycerolipid/glycerophospholipid metabolism (dre00564), Oocyte meiosis (dre04114), Notch signaling (dre04330), and Cell cycle pathways (dre04110). The KEGG enrichment analysis of temperature-sensitive genes in ZZm testes revealed pathways associated with ferroptosis, glycerolipid and glycerophospholipid metabolism, oocyte meiosis, Notch signaling, and cell cycle regulation. Ferroptosis is a lipid peroxidation–driven form of regulated cell death that is closely linked to oxidative stress and has been implicated in heat-induced cellular damage in vertebrate tissues, including the testis. Its enrichment, together with altered lipid metabolic pathways, suggests that elevated temperature imposes oxidative and metabolic stress on ZZm testes, potentially affecting membrane integrity and cellular homeostasis. In parallel, enrichment of cell cycle and Notch signaling pathways indicates modulation of mechanisms involved in cell fate decisions, proliferation, and tissue maintenance. In the testis, these pathways are critical for balancing germ cell differentiation and renewal, particularly under conditions of cellular stress. The enrichment of the “oocyte meiosis” pathway likely reflects changes in general meiotic and cell cycle regulators rather than feminization, and may indicate perturbation or reprogramming of spermatogenic progression under elevated temperature. Together, these results suggest that ZZm testes respond to heat stress primarily through oxidative stress management, regulated cell death, lipid remodeling, and compensatory regulation of cell cycle and developmental pathways, consistent with a stress-adaptive response rather than sex-specific transcriptional reprogramming.

#### 4) Conserved response and genotype-dependent divergence under thermal stress between ZWm and ZZm testes

Among the 921 and 932 temperature-responsive genes identified for ZWm and ZZm, respectively, 142 of them were shared (**Figure 2 J** and **Table S12**). This result suggests that although both genotypes exhibit a similar transcriptional response in the testes to elevated temperature, they appear to achieve this through partially distinct molecular pathways. The list of 142 shared genes included *id1* and *id3* (inhibitor of DNA binding, HLH -1 and -3), *rhoaa* and *rhoab* (*ras* homolog gene family, member Aa and Ab), associated with the TGF-beta signaling pathway, and genes involved in the Ferroptosis pathways, including *gpx4b* (glutathione peroxidase 4b), *sat1a.2* and *sat1b* (spermidine/spermine N1-acetyltransferase 1a, duplicates -1 and -2). Interestingly, a set of genes involved in epigenetic processes such as the *hdac8* (histone deacetylase 8), *hinfp* (histone H4 transcription factor), *kat5b* (lysine acetyltransferase 5b), *mta3* (metastasis-associated 1 family member 3), *wtap* (WT1 associated protein), and *kdm6ba* (lysine (K)-specific demethylase 6B, a) were also present. Among the genes shared between both genotypes, several play important roles in gonadal development and sexual differentiation. These include *wtap*, which interacts with Wt1 to regulate mRNA splicing and methylation (m6A) during gonadal differentiation (Jia et al., 2020; Little et al., 2000; Wilhelm et al., 2025). The *kdm6ba* gene encodes an epigenetic regulator responsible for H3K27me3 demethylation and contributes to chromatin remodeling mechanisms involved in cell fate determination, germ cell differentiation, and the modulation of sex-specific developmental pathways (Ma et al., 2022). Notably, *kdm6ba* expression was significantly modulated by temperature, indicating that thermal stress may directly influence epigenetic regulatory landscapes in the testes of both sex-genotypes (**Fig. S6A**). Comparison of *kdm6ba* expression levels between phenotypic males (ZZm and ZWm) and females (ZWf) at control and elevated temperatures showed lower expression in phenotypic males, regardless of genotype, when compared to females. Exposure to 36°C, but not 34°C, further decreased expression levels in males (**Fig. 3**). Similarly, *id1* and *id3*, key regulators of cell proliferation and differentiation during gonadal development (Saga, 2022), displayed temperature-dependent expression patterns **(Fig. S6B**), suggesting an effect of elevated temperature on pathways controlling germ cell fate and tissue organization. Additional temperature-responsive genes included *ddx43*, a germ cell-specific RNA helicase implicated in germline maintenance (Tian et al., 2017) (**Fig. S6C**), and *hspa4b*, a heat shock protein associated with testicular development and cellular stress responses (He et al., 2013) (**Fig. S6D**). The altered expression of these genes under elevated temperature conditions supports a coordinated transcriptional response linking thermal stress to both germline regulation and cellular protection mechanisms. Together, these results indicate that increased temperature induces consistent and biologically meaningful changes in the expression of genes involved in epigenetic regulation, germ cell differentiation, and stress adaptation, highlighting the potential impact of thermal stress on molecular pathways underlying reproductive development and processes associated with sex reversal.

**Figure 3.**
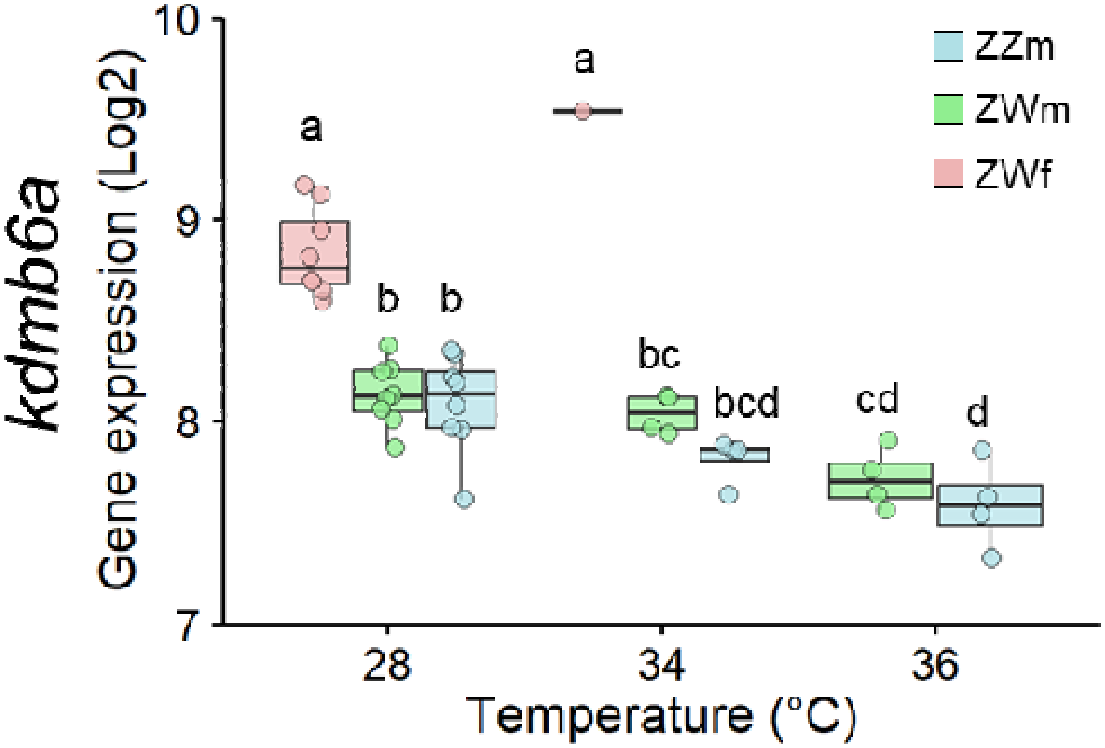
Temperature-dependent expression of representative heat-responsive in lysine (K)-specific demethylase 6B, a (*kdm6ba*) gene in ZWf, ZWm, and ZZm gonads. Statistical differences among groups were assessed using a two-way ANOVA followed by Tukey’s post-hoc test (*P* < 0.05).

## Discussion

### Genotype- and family-dependent transcriptomic responses to thermal stress in ZZm and ZWm testes

Understanding gene expression programs in fish gonads under both control and elevated temperature conditions is critical for elucidating how environmental and genetic factors interact to shape testicular development. This understanding is particularly relevant in Nadia zebrafish, a strain with chromosomal sex determination in which all ZZ individuals develop testes directly and breed as males regardless of temperature; in contrast, all ZW fish initially develop ovaries, and while most breed as females, some experience oocyte loss in juvenile development as the gonad changes from a juvenile ovary into a testis and the individual becomes a fertile neomale (Wilson et al., 2014, 2024). Some Nadia ZW fish became neomales even at control temperatures (28°C) under standard animal husbandry conditions, and the frequency of neomales increased in ZW individuals that experienced elevated temperatures during the critical window of sex differentiation (Valdivieso et al., 2022). Our main analysis focused on testes of ZZm and ZWm males at 90 dpf, capturing the long-term persistent transcriptional effects of transient early thermal exposure during gonadal development between 18 and 32 dpf. This developmental window encompasses the critical period of sex differentiation (Maack and Segner, 2003; Uchida et al., 2004), allowing us to assess how early thermal stress influences testicular gene expression profiles later in life.

Our analysis of differentially expressed genes revealed that in control conditions (28°C), the gonadal transcriptomes of genotypic males (ZZm) and neomales (ZWm) are strikingly similar, with essentially no (0–2) differentially expressed genes. This result suggests that once testicular development is established, a W chromosome likely does not substantially alter the overall transcriptional profile in ZWm individuals. In contrast, exposure to elevated temperatures induced a more pronounced divergence in gene expression patterns between ZZm and ZWm gonads, particularly in Family-B and notably within ZZm fish, influencing several genes and pathways involved in sex differentiation. This observation suggests that the transcriptional response to thermal stress is not uniform and may vary depending on both genetic background (family) and sex-chromosome genotype (ZZ or ZW). Such family-specific responses highlight the critical role of the genetic component in modulating the molecular impact of the heat during gonadal development, consistent with previous studies reporting strain-dependent sensitivity to environmental masculinization (Hosseini et al., 2019b; Ribas et al., 2017a; Valdivieso et al., 2020; Wilson et al., 2014). Furthermore, our results supported the idea that the genotype, especially the presence or absence of the W chromosome, may interact with thermal cues in a genotype-dependent manner, influencing the extent and nature of transcriptomic reprogramming during testicular differentiation as was described in zebrafish at 30 dpf (Wilson et al., 2024). However, classical pairwise comparisons involving multiple biological factors (genotype, temperature, and family) are inherently limited in their ability to disentangle interaction effects and to provide an integrated interpretation of their relative contributions. To overcome this limitation, we applied a variance partitioning framework to quantify the proportion of transcriptomic variance attributable to each factor, while explicitly accounting for family-specific effects as a covariate.

### Baseline testes transcriptional profiles revealed differences between ZZm and ZWm

The significant enrichment of innate immune-related pathways, specifically Herpes simplex virus 1 infection and RIG-I–like receptor (RLR) signaling pathways, together with steroid biosynthesis among the genes showing the highest variation between ZWm and ZZm testes, indicated a putative intrinsic difference in basal immune activity between the two male types under control conditions. These signatures do not reflect an active viral infection but suggest constitutive expression of innate antiviral components in ZWm gonads, thus heightened basal “immune-alert” like-state (Bravo et al., 2023; Wilson et al., 2024). Such differences aligned with evidence that sex-related factors modulate antiviral immunity in teleosts. In zebrafish, gonadal differentiation and immune responsiveness are closely linked, with sex-biased expression of regulators such as *cyp19a1a* (aromatase), essential for female development (Lau et al., 2016), shaping interferon signaling and antiviral competence (Lu et al., 2022). High aromatase levels in females can dampen IFN responses via degradation of key mediators of RLR signaling, whereas males with lower aromatase activity exhibit stronger antiviral immunity. Overall, these findings highlight that sex-dependent basal immune tone can influence stress responses, cell survival, and developmental trajectories in fish gonads, potentially predisposing ZWm individuals to altered gonadal fates, even in the absence of apparent stressors such as temperature.

### Transcriptional profiles in ZWm and ZZ testes under heat stress

Upon exposure to elevated temperatures, the ZWm testes exhibited high variation in genes involved in fatty acid degradation, PPAR signaling, p53-mediated apoptosis, and ribosome biogenesis. These results suggest that thermal stress intersects with intrinsic metabolic and cell-survival pathways to influence gonadal fate. Notably, the activation of p53-dependent apoptotic genes mirrors observations in Fanconi anemia complementation group L (*fancl*) mutants, where meiosis failure leads to germ cell loss that compromises oocyte survival and triggers female-to-male sex reversal in zebrafish (Rodríguez-Marí et al., 2010). Concurrently, modulation of lipid metabolism and PPAR signaling may further influence steroidogenic capacity, thereby reinforcing masculinization development under high-temperature conditions, as described in medaka (Hara et al., 2020). The activation of PPAR signaling has also been shown to play a pivotal role in steroid hormone biosynthesis, which is involved in male gonadal development in zebrafish (Ribas et al., 2017a; Wang, 2024). Interestingly, a similar pattern has been reported in neomales in the Chinese tongue sole, which display highly expressed proteins in the PPAR signaling pathway (Ye et al., 2020). Upon exposure to elevated temperatures, ZZm testes exhibited high variation of genes involved in Notch signaling, alongside pathways related to Ferroptosis, Meiosis, and Cell cycle regulation. Notch signaling, a conserved pathway governing cell fate decisions and proliferation, plays a critical role in gonadal development by regulating the differentiation and maintenance of supporting somatic cells, including Sertoli cells in testes (Garcia et al., 2013). Its modulation under heat stress likely impacts spermatogenesis and cell cycle dynamics, potentially coordinating the proliferation of somatic and germline cells in response to environmental cues.

### Divergent and shared molecular responses in ZWm and ZZm testes under thermal stress

The identified list of genes showing different enrichment pathways between the ZWm and ZZm testes supports the hypothesis that there exist two distinct molecular pathways for testis development in zebrafish (Luzio et al., 2021; Wilson et al., 2024). In ZWm testes, pathways related to fatty acid metabolism, PPAR signaling, and p53-mediated apoptosis suggest that metabolic remodeling and germ cell attrition are key drivers of male gonadal fate, particularly under thermal stress. Conversely, in ZZm testes, enrichment of Notch signaling, ferroptosis, and cell cycle regulation indicates a mechanism focused on the coordination of somatic and germline proliferation to maintain testicular homeostasis. These contrasting molecular signatures imply that zebrafish utilize both stress-responsive and developmental programs to regulate testis differentiation, highlighting the interplay between intrinsic genetic networks and environmental cues in shaping gonadal fate. Nevertheless, we also identified a subset of 142 genes shared between ZWm and ZZm testes that exhibited high variance values in the variance partitioning in both models under thermal stress, suggesting the existence of core regulatory components that may influence testicular development, regardless of the specific secondary/complementary molecular trajectory. This list contained genes involved in epigenetic mechanisms (*kdm6ba* and *hdac8*), the stress response (*hspa4b* and *wtap*), reproduction (spermidine/spermine N1-acetyltransferase 1b), along with other genes of interest, such as *id3* and *ddx43* that can have a substantial role in male differentiation. In reptiles, overexpression of *kdm6ba* induces testicular differentiation in a temperature-dependent sex determination system, as observed in the red-eared slider turtle (*Trachemys scripta elegans*) during embryonic stages (Chen et al., 2024). In our study, we analyzed gonads at 90 days post-fertilization in zebrafish and observed that *kdm6ba* expression is also temperature-dependent, although negatively correlated. This discrepancy mirrors differences in the sex ratio response to elevated temperatures between reptiles (usually feminization) and fish (usually masculinization). In any case, while the temporal dynamics and regulatory context may differ between reptiles and zebrafish, this observation suggests that *kdm6ba* may still contribute to modulating gonadal fate in response to environmental cues in fish, potentially influencing the sex differentiation process as is described in Nile tilapia (*Oreochromis niloticus*) (Qin et al., 2022; Lu et al., 2025). This observation was further supported by the comparison of *kdm6ba* expression levels between phenotypic males (ZZm an dZWm) and females (ZWf) (**Fig. S7**). The *kdm6ba* encodes a histone H3K27 demethylase, a key epigenetic regulator involved in chromatin remodeling and transcriptional activation during developmental fate decisions. The consistently higher expression of *kdm6ba* in testes relative to ovaries, together with its temperature sensitivity, suggests that this gene operates at the intersection of epigenetic plasticity and sex determination pathways. These results support a central role for *kdm6ba* as an epigenetic mediator linking environmental cues to gonadal differentiation in zebrafish. High temperature-induced masculinization involves extensive epigenetic reprogramming, affecting gene expression and cellular pathways that govern gonadal differentiation. Environmental cues such as elevated temperatures can trigger chromatin remodeling, DNA methylation changes, and histone modifications, ultimately influencing the fate of germ cells and supporting somatic cells during gonad development. Importantly, the effects of thermal stress can differ depending on genetic sex: in ZZ individuals, epigenetic changes may primarily fine-tune testis development, whereas in ZW individuals, these modifications can contribute to female-to-male sex reversal (Shao et al., 2014). Studying these epigenetic mechanisms is therefore essential to understand the molecular basis of sex plasticity in fish, revealing how environmental factors interact with genetic sex to shape gonadal fate and ultimately affect population sex ratios, reproductive success, and adaptive responses in teleosts (Wang et al., 2023)

### Temperature-responsive genes may reflect early sex differentiation trajectories

Although our transcriptomic analyses were performed at 90 days post-fertilization, several of the temperature-responsive genes identified are known to act during early gonadal differentiation and are therefore likely to reflect the stabilization of sexual trajectories initiated during the critical window of sex differentiation around 18 dpf. Elevated temperature is known to bias sex ratios during this early developmental stage in zebrafish, and the molecular programs triggered at that time are expected to leave persistent transcriptional and epigenetic signatures in the developing gonad. Genes such as *kdm6ba*, *id1*, *id3*, and *ddx43*, which are involved in epigenetic regulation, cell fate decisions, and germ cell development, are well-positioned to mediate long-term effects of early thermal exposure. Their temperature-dependent expression in juvenile testes suggests that these genes may contribute to maintaining or reinforcing male developmental pathways that were initially established during early sex differentiation. In this context, the transcriptional differences observed at 90 dpf are unlikely to represent de novo responses to temperature, but rather the molecular outcome of sex-specific trajectories shaped earlier in development. Consequently, our results support a model in which thermal stress during the critical period of sex differentiation induces lasting regulatory changes that bias gonadal fate, ultimately manifesting as stable transcriptional differences in the testes. These findings provide a mechanistic link between early environmental cues, such as elevated temperature at 18 dpf, and the molecular architecture underlying sex reversal in zebrafish.

## Conclusions

Our study demonstrates that testicular development in zebrafish is shaped by the interplay between genetic sex and environmental temperature, with both ZW and ZZ genotypes strongly influenced by family background. Under control temperature conditions (28°C), ZZm and ZWm testes exhibit essentially the same transcriptomic profiles, reflecting convergence toward a shared testicular program regardless of genotypic sex. Exposure to elevated temperatures (34–36°C), however, uncovers genotype-specific transcriptional responses: ZWm individuals show partial retention of transcriptomic feminization, suggesting that the W chromosome may retain residual feminizing activity even in phenotypic males under heat stress. Furthermore, our results highlight the importance of genetic background as well as the crucial role of epigenetic regulation in mediating these effects. Shared core genes, including epigenetic modulators such as *kdm6ba,* likely act as regulators integrating environmental cues with genetic sex to modulate gonadal fate. Variation across families emphasizes the contribution of inherited genetic background in shaping these responses. Collectively, these findings underscore the complex interplay between genotype, epigenetic programming, environmental factors, and inherited variation in driving sex differentiation and plasticity in zebrafish, providing a framework for understanding temperature-induced masculinization and its broader implications for reproductive biology and population dynamics in teleosts.

## Acknowledgments

We thank Peter Batzel for early help on the bioinformatics.

## Data availability statement

Sequencing raw data are available in the Sequence Read Archive (SRA) database of the National Center for Biotechnology Information (NCBI) under the accession number PRJNA557435.

## Author Contributions Statement

AV, FP, and JHP designed the study. CW and AV conducted the experiments and sampling. AV and PB did the subsequent analysis. AV made the plots. AV, FP, and JHP wrote the manuscript. All authors read, corrected and approved the final manuscript.

