## Supplementary Figures for "Transcriptome profiling of ZZ and ZW testes following high-temperature-induced masculinization in a genotypically sex-determined zebrafish (*Danio rerio*) strain"

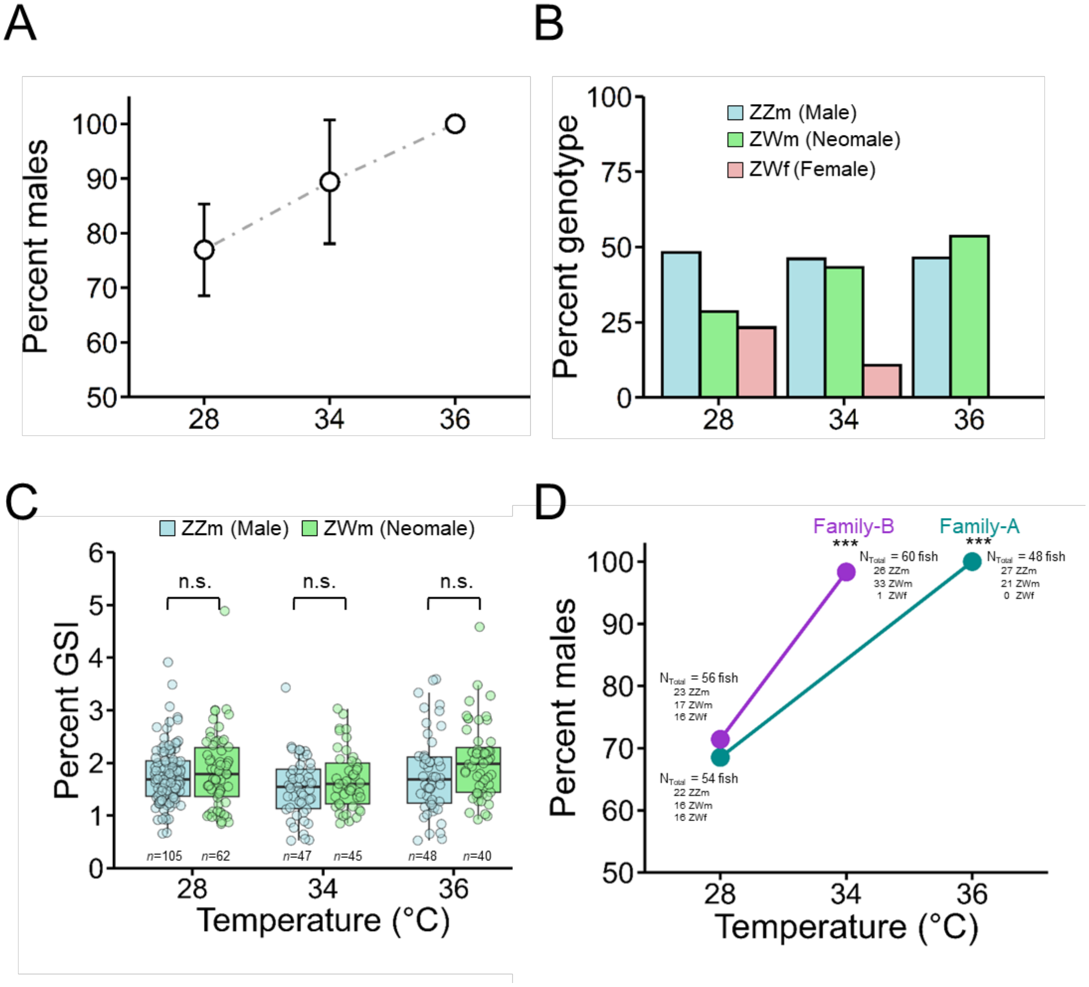


**Figure S1. The impact of temperature on sex differentiation, genotype distribution, and male proportions in zebrafish families of the Nadia strain. A)** Percent (mean ± SEM) of the population developing as phenotypic males, including both ZZ and ZW sex-chromosome genotypes, sampled at 90 days post-fertilization (dpf) from six independent zebrafish families of the Nadia strain exposed from 18 to 34 dpf to different temperatures during gonadal development. **B)** Percent of sex-chromosome genotypes observed in the six families of the Nadia strain: males (ZZm), neomales (ZWm), and females (ZWf) **C)** Gonadosomatic index (GSI) for ZZm and ZWm. **D)** Percent of phenotypic males (ZZm+ZZWm) comparing Family-A and Family-B at three thermal conditions (28°C, 34°C, and 36°C). The chi-square statistic is indicated (*** $P < 0.001$). Sample sizes ($N$) for each family are provided at the respective temperatures, showing the number of ZZm, ZWm, and ZWf.

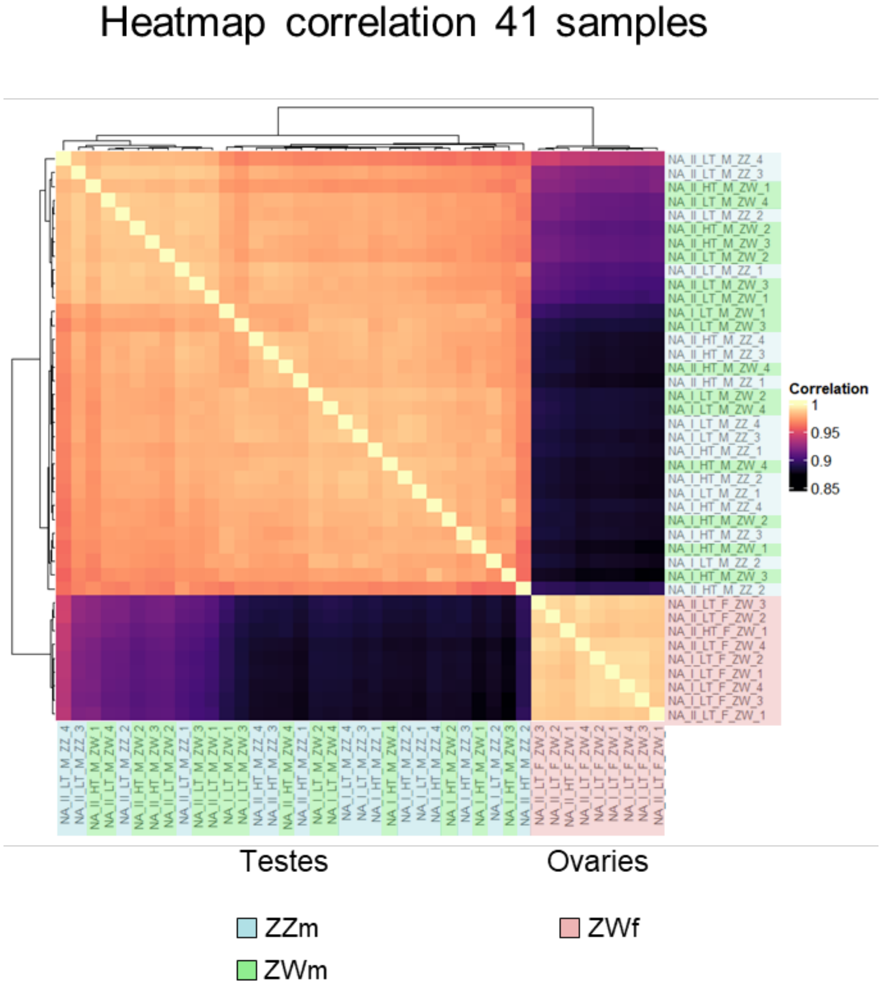


**Figure S2. Heatmap illustrating the hierarchical clustering of sample pairwise correlation coefficients.** Heatmap showing pairwise correlation coefficients among samples based on gene expression profiles. Each cell represents the correlation value between two samples, with the color scale ranging from dark purple (low correlation, ~0.85) to bright yellow (high correlation, 1). Samples are clustered hierarchically, with groupings displayed along both axes. Labels denote sample identifiers, including family, sex-chromosome genotype (ZZ, ZW), phenotypic sex (M: male, F: female), experiment (I = Experiment 1, II = Experiment 2), and temperature treatment (e.g., LT = low temperature, HT = high temperature).

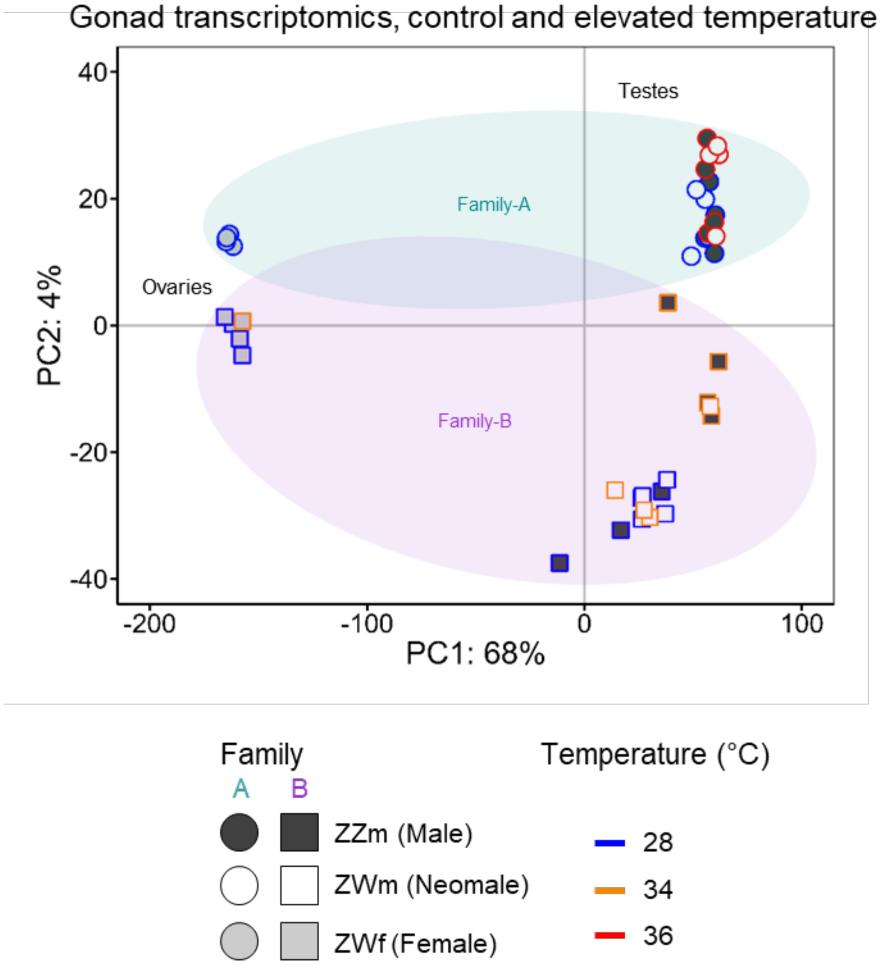


**Figure S3. Principal Component Analysis (PCA) of Gonads of ZWf, ZZm, and ZWm fish exposed to control and elevated temperatures.** Gonads of ZWf (female filled in grey), ZZm (genetic male filled in black), and ZWm (neomales filled in white) fish exposed to control temperature (28°C, blue outline) and to elevated temperature (34°C, orange outline; and 36°C, red outline). Ovaries and testes are shown for Family-A (circle) and Family-B (square).

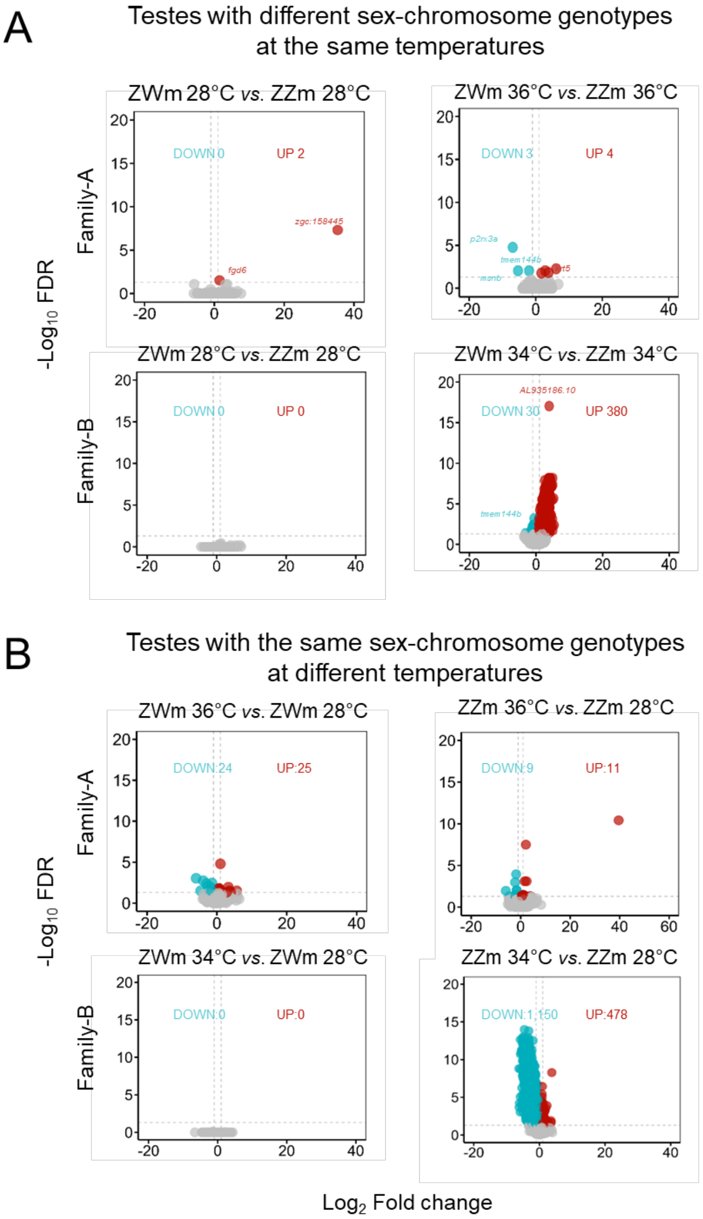


**Figure S4. Volcano plots of differentially up- and down-regulated expressed genes (DEGs) in testes of ZZm and ZWm fish at control and at different temperatures**. **A)** Analysis of DEGs of testes with different sex-chromosome genotypes (ZWm *vs.* ZZm) exposed at the same temperatures by each family. On the left side of the panel, fish were exposed at control (28°C), and on the right side of the panel, fish were exposed at elevated temperature (36°C for Family-A and 34°C for Family-B). **B)** Analysis of DEGs of testes with the same sex-chromosome genotypes exposed at different temperatures at elevated temperature (34°C or 36°C). On the left side of the panel, the ZWm fish, and on the right side of the panel, the ZZm fish. Red dots indicate the over-expressed genes ($Log_2$ Fold change; $FC > 0$) and blue dots indicate under-expressed genes ($log_2$ $FC < 0$) at the significant level of False Discovery Rate ($FDR < 0.05$).

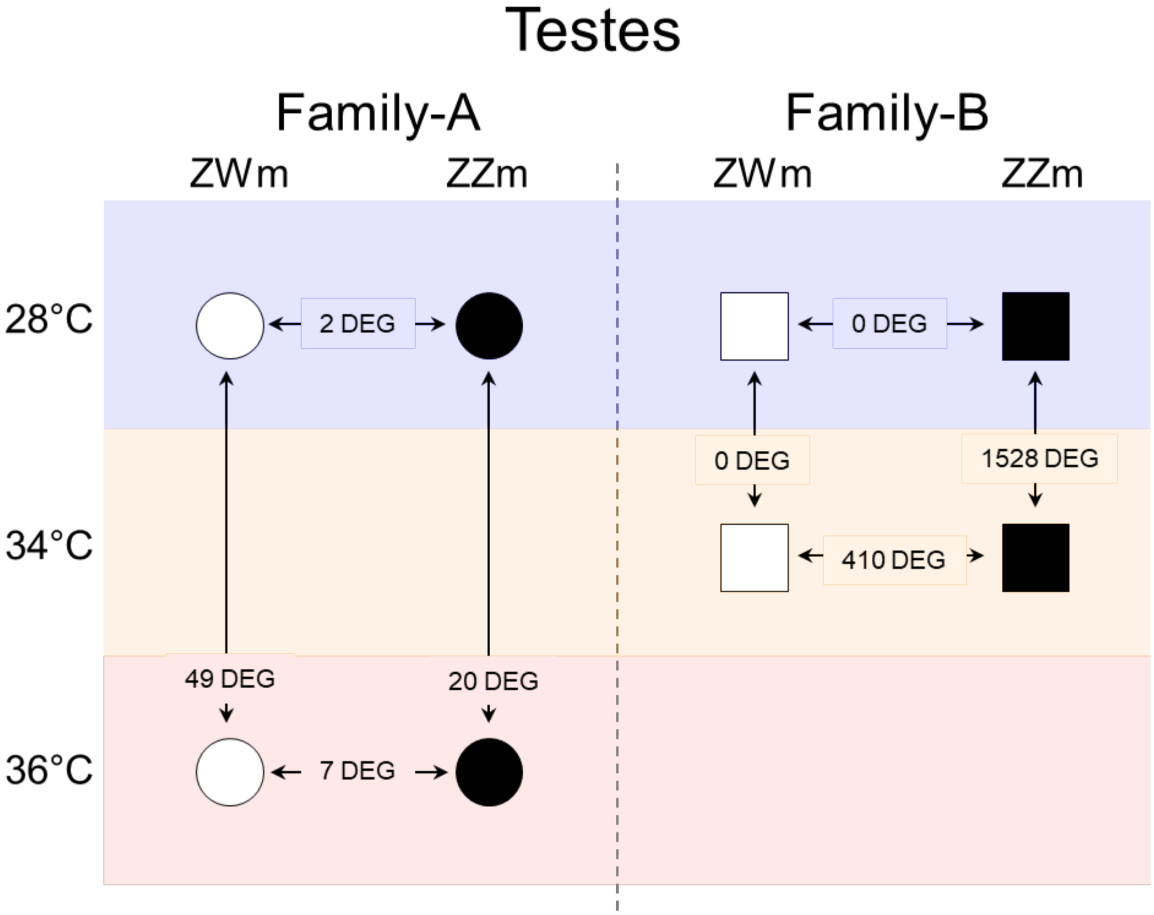


**Figure S5. Schematic summary of the total differentially expressed genes (DEGs; FDR < 0.05) from “Testes with different sex-chromosome genotypes at the same temperatures” and “Testes with the same sex-chromosome genotypes at different temperatures” analyses.** Control (28°C, blue shading) and elevated temperatures (34°C, orange; 36°C, pink shading). The diagram compares testes from different genotypes at the same temperature (horizontal arrows), and testes from the same genotype across different temperatures (vertical arrows), presented separately for Family-A and Family-B. The number of DEGs shown corresponds to those presented in Figure 2.

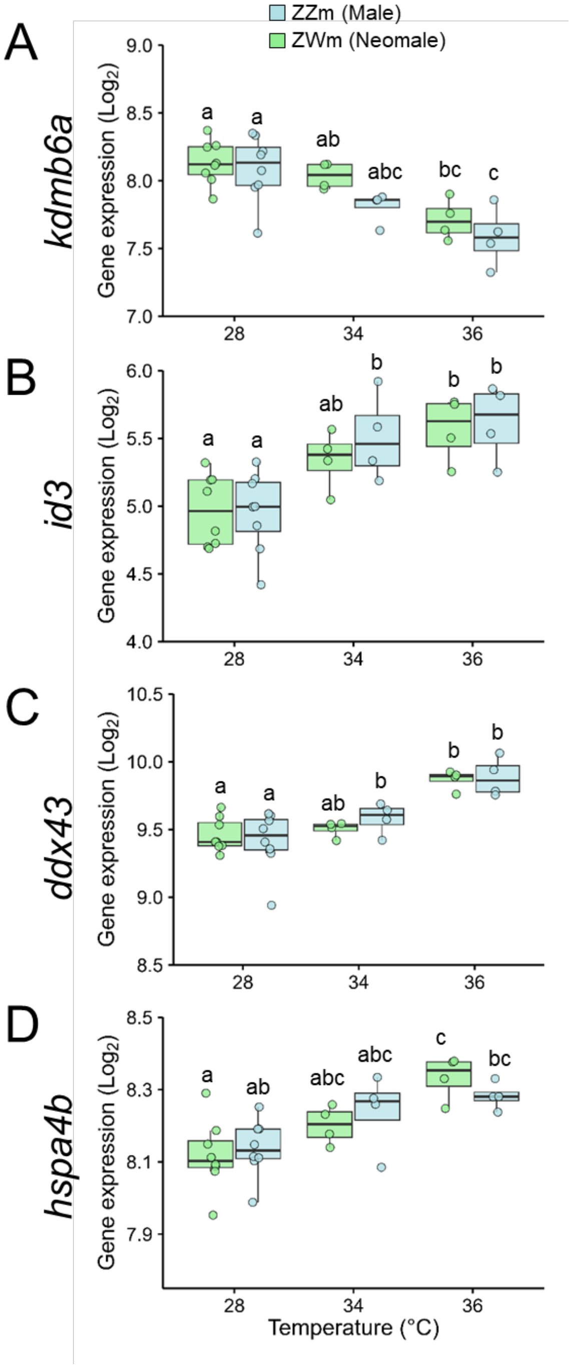



**Figure S6. Temperature-dependent expression of representative heat-responsive genes in ZWm and ZZm testes involved in reproduction and epigenetics.** Boxplots $log_2$-transformed expression levels of genes: **A)** lysine (K)-specific demethylase 6B, a (*kdm6ba*); **B)** inhibitor of DNA binding 3 (*id3*); **C)** DEAD (Asp-Glu-Ala-Asp) box polypeptide 43 (*ddx43*); and **D)** heat shock protein 4b (*hspa4b*). Each point represents an individual sample. Statistical differences among groups were assessed using a two-way ANOVA followed by Tukey’s post-hoc test ($P < 0.05$).
